# Plastic and evolutionary responses of plants to sea level rise alter marsh ecosystem processes: Lessons from an eco-evolutionary model

**DOI:** 10.64898/2026.12.22.776075

**Authors:** Megan L. Vahsen, Jaime Ashander, Samantha Day Briggs, Michael J. Blum, J. Patrick Megonigal, Jason S. McLachlan

## Abstract

Plastic responses to environmental change are increasingly integrated into predictive ecosystem models, whereas evolutionary responses remain largely absent despite evidence that rapid evolution of organismal traits can influence ecosystems at magnitudes large enough to generate eco-evolutionary feedbacks. Here, we present an eco-evolutionary model of coastal marsh accretion and examine how plasticity and evolution may alter ecosystem function by jointly determining plant root-to-shoot ratio responses to sea level rise. We parameterized the model using phenotypic data from “resurrected” ancestral *Schoenoplectus americanus* genotypes and validated predictions using data from their descendants. Our simulations indicate that failing to account for plasticity and evolution results in overpredictions of marsh resiliency. Our reconstructive “plastic-only” projection of root-to-shoot ratio most aligned with descendant phenotypic data, suggesting that plasticity has been a dominant mechanism of trait change over the past century. This work illustrates how to account for plastic and nearly universally overlooked evolutionary processes in a tractable modeling framework.

## Introduction

Predicting genes-to-ecosystem responses to environmental change is a fundamental goal in ecology that is becoming increasingly central to applied fields like coastal restoration. Anthropogenic environmental drivers such as accelerated sea level rise and nutrient deposition can elicit organismal change via plasticity (Crozier & Hutchings 2014; Franks *et al*. 2014; Réale *et al*. 2003) and by shifting the composition of populations via evolution by natural selection (Geerts *et al*. 2015; Hairston *et al*. 2005; Vahsen *et al*. 2023a). Plastic and evolutionary change can occur on similar timescales and can interact to alter ecosystem structure and function, possibly giving rise to biophysical eco-evolutionary feedbacks between organisms and their environment (Fig. 1; Post & Palkovacs 2009; Ware *et al*. 2019).

**Figure 1.**
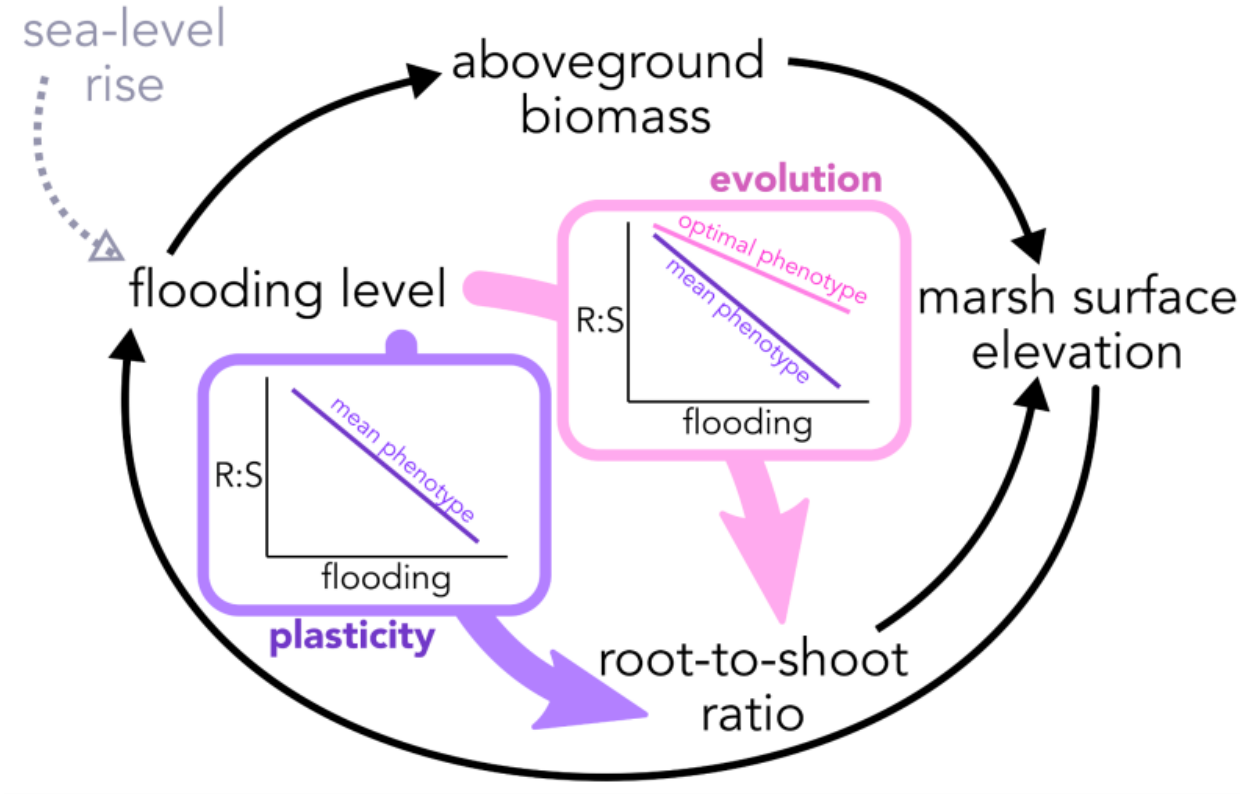
Conceptual schematic of our joint model of eco-evolutionary feedbacks. The ecosystem biophysical feedback model is shown with black and gray arrows and the pink and purple arrows with inset graphs represent the updates to the model that are presented here. Aboveground biomass and root-to-shoot ratio respond to flooding via plasticity (purple arrow), such that aboveground biomass is maximized at intermediate levels of flooding and root-to-shoot ratio declines with increasing flooding. Root-to-shoot ratio also responds to flooding via evolution by natural selection, where the predicted change in root-to-shoot ratio due to Darwinian evolution is proportional to the difference between the mean and optimal root-to-shoot ratio (pink arrow). Aboveground biomass and root-to-shoot ratio influence the marsh surface elevation via subsurface expansion. Changes in marsh surface elevation then feed back to influence flooding levels on the marsh surface which is mediated by sea level rise.

Organismal responses to environmental change are routinely characterized in ecosystem models as trait plasticity in response to environmental drivers (e.g., Lu *et al*. 2019a; Mastrotheodoros *et al*. 2017; Morell *et al*. 2023). For example, biophysical feedbacks between flooding, plant productivity, and accretion (*i.e.*, the vertical increase in soil elevation through aboveground and belowground processes; Kirwan & Megonigal 2013; Vahsen *et al*. 2024) have been integrated into coastal marsh ecosystem models that account for plastic plant trait responses to factors such as sea level rise and rising atmospheric CO_2_ (Morris *et al*. 2002; Rietl *et al*. 2021; Swanson *et al*. 2014; Vahsen *et al*. 2024). By focusing on trait plasticity, these (and most) ecosystem models, do not consider the possible influence of trait evolution by natural selection (*i.e.*, Darwinian evolution) on ecosystem dynamics (Vahsen *et al*. 2023a), whether driven by environmental change or other anthropogenic pressures such as land-use change.

Understanding the potential feedbacks among individual, population, and ecosystem processes has been limited, in part, because empirical and modeling studies investigating outcomes of environmental change have been siloed according to spatiotemporal scale(s) of biological organization as well as by disciplinary and institutional boundaries. For example, ecosystem ecology and evolutionary biology are historically disparate disciplines, kept separate by assumptions that evolutionary processes occur at timescales that are too slow or are not of sufficient magnitude to alter ecosystem dynamics (Hairston *et al*. 2005; Loehle 1988). Evidence is mounting, however, that rapid organismal evolution can meaningfully alter ecosystem structure and function (Monroe *et al*. 2018; Post & Palkovacs 2009; Vahsen *et al*. 2023a; Ware *et al*. 2019).

Accounting for ecological and evolutionary responses in a predictive modeling framework requires scaling across levels of biological organization, as individual variation, the grist of evolution, is expressed and selected in the context of changing biotic and abiotic environments. Considering mechanisms across scales may be critical for making robust predictions, but creating holistic eco-evolutionary models that jointly account for both plasticity and evolution (and respective impacts on ecosystem structure and function) are difficult to parameterize and validate with empirical data (Govaert *et al*. 2019). The few promising examples of such models have thus far largely focused on microbially driven processes (Abs *et al*. 2020; Cherabier & Ferrière 2022) in part because there are few longer-lived organisms for which sufficient data exist on phenotypic and genetic change in response to environmental shifts that are large and rapid enough to induce meaningful selection pressures relative to generation time (but see Post & Palkovacs 2009; Ware *et al*. 2019).

Coastal salt marshes serve as excellent study systems to build and test eco-evolutionary feedback models. Accelerating sea level rise, increasing atmospheric CO_2_, and nitrogen pollution are all projected to affect the resiliency and carbon storage capacity of coastal marshes (Kirwan & Megonigal 2013), reflecting well-understood biophysical feedbacks between plant traits and ecosystem function (Fig. 1b; black and gray arrows). Recent work has demonstrated that plastic and evolutionary shifts in coastal marsh plant traits can be large enough to alter ecosystem functions at decadal and centennial timescales (Blum *et al*. 2021; Lu *et al*. 2019b; Mozdzer *et al*. 2022; Noyce *et al*. 2022; Vahsen *et al*. 2023a). For example, shifts in stem density and allometry in response to elevated CO_2_ and nitrogen deposition can alter predicted marsh accretion rates (Lu *et al*. 2019b). Work using ‘resurrected’ *Schoenoplectus americanus* genotypes has similarly shown that genetic and phenotypic change across the past ∼50 years has been of sufficient magnitude to substantially modify ecosystem function (Vahsen *et al*. 2023a).

Prior efforts, however, did not jointly model trait plasticity and evolution, despite evidence that both processes likely govern trait change and the outcomes thereof (Vahsen *et al*. 2023b). Notably, Vahsen *et al*. (2023a) forecasted marsh accretion and carbon accumulation rates for ancestral (*ca.* 1931–1973) and descendant (*ca.* 1994–2016) *S. americanus* genotypes by initializing a marsh accretion model with plant trait parameters that were informed by empirically derived average values for each age cohort. In that approach, trait differences between ancestral and descendant age cohorts were fixed model inputs, and traits could not change over the course of a simulation. Thus, the ecosystem model used in Vahsen et al. (2023a), the Cohort Marsh Equilibrium Model (CMEM; Vahsen *et al*. 2024), compared the consequences of evolutionary change but lacked any explicit evolutionary mechanism or process. Additionally, the model in Vahsen *et al*. (2023a) only accounted for plasticity in a subset of trait responses to flooding (i.e., aboveground biomass but not belowground biomass).

Here, we present a data-driven, joint eco-evolutionary feedback model (Fig. 1) to describe how plant traits shift in response to environmental pressures and how trait change can alter coastal marsh ecosystem functioning. Our joint model integrates a simplified version of CMEM (Morris *et al*. 2002, 2016; Vahsen *et al*. 2024) and an evolutionary model of organismal response to environmental change (Chevin *et al*. 2010). We parameterized and validated the joint model using data from plants “resurrected” from a buried seedbank and grown in a mesocosm-scale exposure experiment that varied flooding levels (Vahsen *et al*. 2023b; see details below) to test the role of trait plasticity and evolution to explain observed changes in plant phenotype over the past century. We note that using a resurrection ecology approach is not required for parameterizing this type of model, but rather, uniquely allows for model validation of our predictions. Thus, our modeling approach could be applied to a variety of other dominant coastal marsh species for which genetic and phenotypic variation has been studied, like *Spartina alterniflora* (Blum *et al*. 2007; Zerebecki & Hughes 2025) or *Phragmites australis* (Saltonstall & Meyerson 2016). Our approach could also be applied even more generally, given a replacement of the marsh accretion model with an ecosystem model from an entirely different system (*e.g.*, grasslands) that allows for linking evolutionary and ecosystem processes through plant traits.

## Methods

The two component sub-models that comprise the joint eco-evolutionary model described here are well-established in wetland ecosystem ecology and evolutionary biology, respectively. The marsh accretion model uses inputs on sea level rise, suspended sediment concentration, and plant traits to make predictions of accretion and carbon accumulation on annual timesteps. The specific derivation of the ecosystem model described below follows CMEM and its precursor the Marsh Equilibrium Model (MEM; Morris *et al*. 2002), although there are several other related models in the literature (*e.g.*, Rietl *et al*. 2021; Swanson *et al*. 2014). Briefly, the model presented here allows suspended sediment to fall out of the water column as it passes over the marsh surface, mediating surface accretion. Belowground traits like roots and rhizome growth (and related conditions like restricted decomposition due to frequent inundation) expand marsh soils, building the surface elevation of the marsh through the accumulation of belowground carbon stores (Kirwan & Megonigal 2013).

The evolutionary sub-model is derived from a quantitative genetics model developed by Chevin *et al*. (2010) wherein a trait of interest shifts via plasticity and evolution by natural selection over time in response to a sustained environmental change. The change in that trait over time is jointly determined by the mean phenotypic response to the sustained environmental change (*i.e.*, plasticity) and the optimal phenotypic response to the sustained environmental change (*i.e.*, environmental sensitivity of selection), wherein the optimal phenotype is one that maximizes fitness (Fig. 1). Specifically, when the mean phenotype in a population deviates from the optimal phenotype, natural selection shifts the genetic component of the trait towards the optimum (Chevin *et al*. 2010). Uniting ecosystem and evolutionary processes into a single model — joined through the plant trait variables in each sub-model — allowed us to assess the relative effect of evolution and plasticity on coastal marsh carbon accumulation and resiliency to sea level rise, while explicitly accounting for biophysical feedbacks between plant traits and ecosystem state (Fig. 1).

Building on previous work suggesting that both plasticity and evolution govern trait change on decadal to centurial timescales in *S. americanus* (Blum *et al*. 2021; Vahsen *et al*. 2023a, b), we selected root-to-shoot ratio as the trait of interest in our eco-evolutionary model simulations. Vahsen et al. (2023a) showed that evolution of the ratio can have consequential effects on ecosystem functioning where higher ratios increase the rates of soil surface accretion and soil carbon accumulation in organic marshes like those in the Chesapeake Bay for which this modeling exercise is situated. We selected sea level rise to be the environmental driver and selective agent of interest in our eco-evolutionary model simulations because root-to-shoot ratios are highly plastic in response to flooding, reflecting a trade-off between resource acquisition belowground and mitigation of flooding stress aboveground (Bloom *et al*. 1985; Langley *et al*. 2013). Fitness is thus maximized at an intermediate phenotype that changes as a function of flooding. There are substantial data available from a mesocosm experiment (Vahsen *et al*. 2023b) to inform continuous relationships between flooding and root-to-shoot ratios. Additionally, rates of relative sea level rise in the Chesapeake Bay are among the highest globally (Ezer 2023). Thus, it is likely that sea level rise is a strong selective driver acting on coastal plant populations in the region.

### Model specification

First, we specified a sea level rise scenario to which plant traits and the ecosystem-at-large can respond to, as:

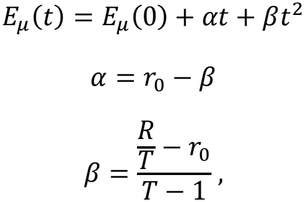

where *E_μ_*(0) is the initial mean sea level (cm), *r*_0_ is the initial rate of sea level rise (cm yr^-1^), *R* is the total amount of sea level rise during the scenario (cm), and *T* is the total number of years in the scenario (Sweet *et al*. 2017; Vahsen *et al*. 2024). Thus, *α* is the linear rate of sea level rise and *β* accounts for acceleration in that rate via parabolic curvature, where *β* can accommodate acceleration in the rates of sea level rise observed over the past several decades (Sweet *et al*. 2017). We then calculated the mean high and low tides (*E*_ℎ_) and (*E_l_*), for each year assuming that the relative tidal amplitude was constant through time (*i.e.*, *E*_ℎ_(0) − *E_μ_*(0) = *E*_ℎ_(*t*) − *E_μ_* (*t*) and *E_μ_*(0) − *E_l_*(0) = *E_μ_*(*t*) − *E_l_*(*t*)).

Next, we calculated the mass of sediment that is laid on the marsh surface each year via tidal flooding (determined by the sea level rise scenario above), which is a process that is not mediated by plant traits in this model specification (Vahsen *et al*. 2024). To do this, we calculated the fractional flooding time *F(t)*, which is the fraction of time the marsh surface is flooded as a function of sea level and the marsh elevation at that time step, following

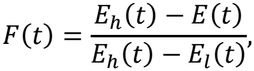

where *E*(*t*) is the marsh surface elevation at time *t*, and restricting *F* such that 0 ≤ *F*(*t*) ≤ 1 (the marsh cannot be flooded more than 100% of the time or less than 0% of the time).

Inorganic sediment is delivered to the marsh surface as a function of fractional flooding time (*F*) and a capture rate (*q*), which is the number of times the sediment settles out of the water column in each tidal cycle. The product of *F* and *q* is bound between 0 and 1, illustrating that existing sediment cannot be eroded from the marsh surface and the maximum sediment capture fraction must be ≤ 1.

The sediment mass that is delivered to the marsh surface (*M*) is then calculated as,

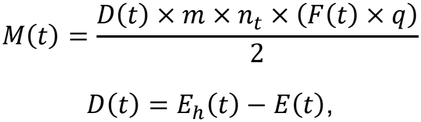

where *D* is the depth of water above the marsh surface (divided by 2 to account for tidal oscillations), *m* is the suspended sediment concentration, and *n_t_* is the total number of tidal cycles each year.

Aboveground biomass and root-to-shoot ratio are the two plant traits in our model that govern accretion and carbon accumulation dynamics. In our model, aboveground biomass does not evolve over time and only responds plastically to sea level rise, which is consistent with previous work showing little evolutionary change in aboveground biomass over the past ∼50 years (Vahsen *et al*. 2023a). Prior to modeling aboveground biomass, we first converted the current elevation of the marsh to a relative tidal elevation (*E*^∗^)

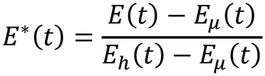

such that *E*^∗^ values greater than 1 are elevations above the mean high water line (*E*_ℎ_) and values less than -1 are elevations that are below mean low water (*E_l_*). This standardization simplifies predictions of aboveground biomass because the amount of flooding and marsh surface elevation change as the simulation progresses.

We modeled aboveground biomass *B*(*t*) as a parabolic function of relative tidal elevation

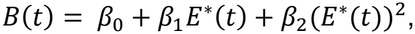

with the regression coefficients *β*_0_, *β*_1_, *β*_2_ being described using ecologically relevant parameters:

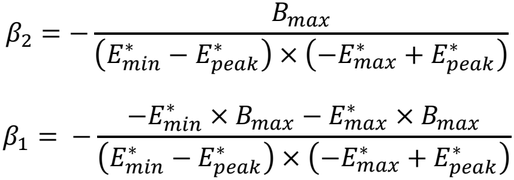

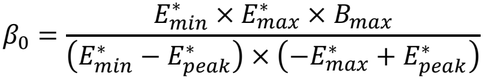

where *E_min_* and *E_max_* are the lower and upper elevation limits of vegetation growth, *B_max_* is the peak aboveground biomass, and *E_peak_* is the elevation at which aboveground biomass is at its peak. We assumed a symmetrical parabolic growth curve, such that 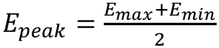.

We then modeled root-to-shoot ratio (*φ*) as a function of relative tidal elevation, both via plasticity and evolution by natural selection. We characterized plasticity of root-to-shoot ratio to flooding as

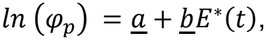

where *ln* (*φ_p_*) is the predicted root-to-shoot ratio due to plasticity, *<u>a</u>* and *<u>b</u>* are the intercept and slope of the mean phenotype’s reaction norm as shown in Fig. 2a,b. Thus, *<u>b</u>* quantifies the magnitude of plasticity of root-to-shoot ratio in response to flooding (*i.e.,* lower relative tidal elevation).

**Figure 2.**
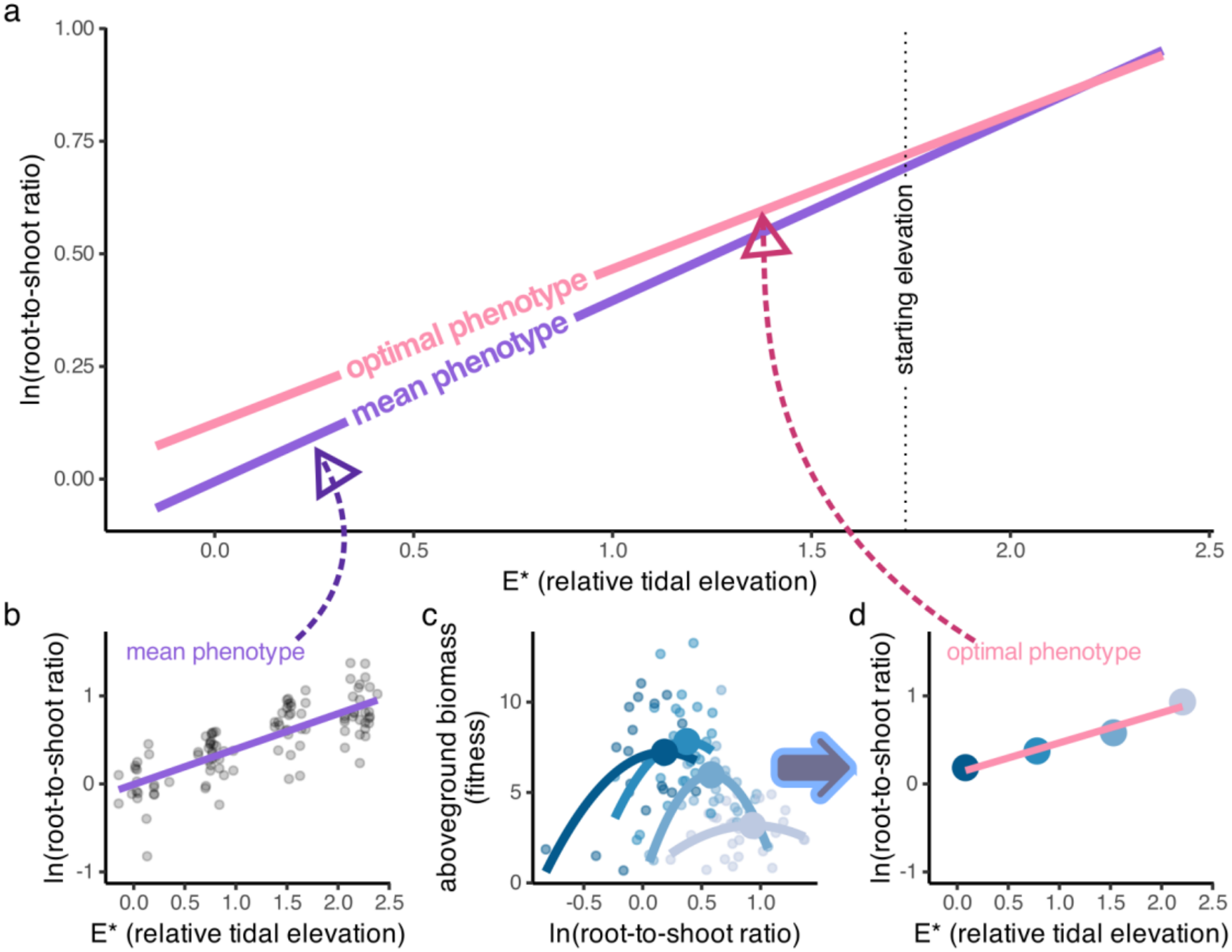
(**a**) Reaction norms of mean phenotype and optimal phenotype for ancestral genotypes (*ca.* 1895-1947) in response to flooding for the natural-log of the root-to-shoot ratio. More positive values of *E*^∗^ represent less flooding and more negative values represent more flooding. (**b**) Reaction norm of ln(root-to-shoot ratio) in response to flooding with ancestral experimental data used for parameterization (n = 104). The slope of the line represents the plasticity parameter, *b*. (**c**) Calculating the optimal phenotype (*i.e.*, the one that maximizes fitness) across each of the four flooding levels (light blue = least flooded, dark blue = most flooded) using experimental data for ancestral genotypes (n = 104). Large blue points represent the peak of the parabola for each level of flooding. (**d**) Reaction norm of the optimal phenotype values as a function of flooding. The slope of the line represents the environmental sensitivity of selection parameter, *B*. The large blue points in (d) are the same values of ln(root-to-shoot ratio) as those represented in (c). Note: the y-axis scale in (a) is different than that of (b) and (d).

We then calculated the mean amount of change in the intercept *<u>a</u>* between generations due to evolution (*i.e.*, change in the breeding value) following Chevin *et al*. (2010) as

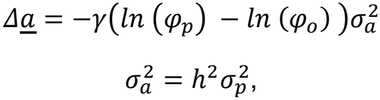

where *γ* is the strength of selection, *ln* (*φ_p_*) is the natural log of the predicted mean phenotype, *ln* (*φ_o_*) is the natural log of the predicted optimal phenotype, (*i.e.*, the phenotypic value that maximizes fitness; see *Model parameterization* section below), 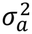 is the additive genetic variance, ℎ^2^ is heritability, and 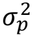 is phenotypic variance. The optimal phenotype is calculated via a linear reaction norm that relates flooding to the phenotype at which fitness is maximized:

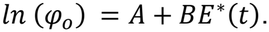

Here, *B* is the environmental sensitivity of selection (Chevin *et al*. 2010) and *A* is the “optimal phenotype in the reference environment (*E*^∗^ = 0)” as shown in Fig. 2a,d. In our case, the optimal phenotype *ln* (*φ_o_*) represents the value of *ln* (*φ*) at which fitness (*i.e.*, aboveground biomass) is maximized.

We calculate the updated root-to-shoot ratio at each time step considering both plastic and evolutionary trait change as

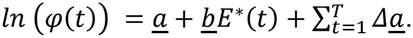

### Model parameterization

We informed parameters in the eco-evolutionary model using empirical data where possible and adopted reasonable values given the literature or values as specified in previous simulations of CMEM when empirical constraint was not possible (Table S1). For plant trait and ecosystem model parameters, we parameterized the model with values reasonable for the year 1920 and simulated the model forward 100 years to 2020.

We used data from a mesocosm experiment published in Vahsen *et al*. (2023b) during which we exposed replicates of 32 genotypes of *Schoenoplectus americanus* to both elevated and ambient atmospheric CO_2_ and six possible flooding levels across two sites that varied in salinity. We parameterized the model using data from ancestral genotypes that were resurrected from soil-stored seedbanks and estimated to originate from 1895 to 1947 (see Vahsen *et al*. 2023b for details). We used root-to-shoot ratios for the observations within this experiment that were grown at the four highest elevations (those that had minimal mortality; n = 104).

To calculate the strength of stabilizing selection (*γ*), we fit a quadratic relationship between the natural-log of the root-to-shoot ratio (*ln* (*φ*)) and fitness (*w*), which we defined as aboveground biomass:

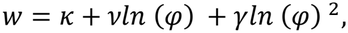

where *κ*, *ν*, and *γ* represent quadratic regression coefficients characterizing the relationship between root-to-shoot ratio and fitness (Fig. S1). The absolute value of the estimated regression coefficient for the squared term directly equates to the strength of stabilizing selection (*γ*), which in this case was estimated to be 4.21 (95% confidence interval: [2.03, 6.39]).

To estimate phenotypic variance 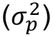 and heritability (ℎ^2^), we first fit a linear model to the root-to-shoot *ln* (*φ*) data from the mesocosm experiment (Vahsen *et al*. 2023b). Fixed effects in the model included the manipulated environmental variables (CO_2_ [categorical; two levels], elevation [continuous], salinity [categorical; two levels]), and their interactions, a quadratic term for elevation, a term for genotype provenance [categorical; two levels], and variables that controlled for exogenous variation in the data due to experimental set-up (initial weight of the propagule [continuous] and timing of planting [categorical; three levels]). We estimated phenotypic variance 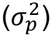 as the variance of the residuals from this linear model (*i.e.*, variability in *ln* (*φ*) after accounting for experimental treatments and set-up).

We then fit a random effects model (with genotype as the random intercept) to the residuals from the previously described linear model. We calculated the intraclass correlation coefficient (ICC) using the random effects model, also known as “repeatability”, as a proxy for broad-sense heritability (ℎ^2^), as follows:

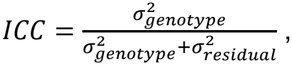

Where 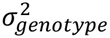 is the between-genotype variance and 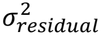 is the residual variance in the random effects model. ICC here represents the proportion of phenotypic variance that is due to genotype and can be used as an upper limit for heritability (but see Dohm 2002).

We characterized the reaction norm for mean phenotype (intercept *<u>a</u>* and slope *<u>b</u>*) by fitting a linear regression to the natural-log of the root-to-shoot ratio as a function of relative tidal elevation, converting elevations of plants in the experiment to metrics of relative flooding (*E*^∗^), where higher values of *E*^∗^ represent less flooding and lower values of *E*^∗^ represent more flooding (Fig. 2a). The slope of regression for “mean phenotype” in Fig. 2a,b represents the plasticity parameter *<u>b</u>*, and *<u>a</u>* represents the mean intercept of the reaction norm, or the initial breeding value (Chevin *et al*. 2010).

Finally, we characterized the reaction norm for optimal phenotype by first calculating the optimal natural-log of the root-to-shoot ratio (*i.e.*, the value that maximizes fitness) at each categorical flooding level in the experiment (n = 4). To do this, we fit a quadratic regression to aboveground biomass (*i.e.*, relative fitness) data as a function of the natural-log of the root-to-shoot ratio data and calculated the trait value that coincided with the peak of the parabolic curve (Fig. 2c). We then regressed those optimal values against their relative tidal elevations (Fig. 2d). The slope of this regression represents the “environmental sensitivity of selection” *B* (Chevin *et al*. 2010).

### Model simulations

We used the joint eco-evolutionary numerical model to perform several different types of simulations to understand the relative roles of plastic and evolutionary trait change in driving the marsh ecosystem processes of accretion and carbon accumulation. First, we simulated the model using a reconstructive, “nowcast” framework, starting in 1920 and predicting forward to 2020. We did this for three scenarios: wherein root-to-shoot ratio was (1) constant, (2) allowed to shift via plasticity in response to sea level rise, and (3) allowed to shift via both plasticity and mean trait evolution via natural selection in response to flooding. We then compared root-to-shoot ratios and relative tidal elevations for each scenario to the observed phenotypic data for descendant genotypes (*ca.* 2003-2016; n = 150) from the same mesocosm experiment that yielded the ancestral phenotypic data used to parameterize the model (Vahsen *et al*. 2023b). The availability of historical and modern data on plant traits thus allowed us to assess which of the hypothesized mechanism(s) (*i.e.*, plasticity, evolution, both, or neither) influenced phenotypic change over the last century.

### Model assumptions

The evolutionary component of the eco-evolutionary model includes some assumptions that could affect the emergent dynamics of the full model. These include the standard assumptions of a Wright-Fisher population model, which are reviewed in Chevin *et al*. (2010). First, we are modeling an isolated population with no migration or gene flow, and with non-overlapping generations. Second, the model assumes that plasticity itself does not evolve over time. Third, the model assumes that heritability (ℎ^2^) and strength of stabilizing selection (*γ*) do not change with the environment. This does not imply that selection is constant through time, however, because directional selection experienced by the population changes through time as sea level rises. Rather, how steeply fitness declines as the mean phenotype departs from the optimum (*i.e.*, stabilizing selection) is constant across flooding levels. In contrast to Chevin *et al*. (2010), to simplify the model formulation, we additionally assumed that plasticity in root-to-shoot ratio has no fitness cost. Note that in applying Wright-Fisher population assumptions to our study system, we assume that the generation time of the plant is one year. Previous data from a long-term experiment with *S. americanus* reported that an average of ∼10% of stems were flowering during each annual census (Kudoh *et al*. 2023), which suggests that flowering is common enough at the population-level for sexual reproduction to occur on an annual basis. Finally, inferences from our model account for only one trait in response to one environmental driver, with trait-environment relationships being measured in a mesocosm experiment (Vahsen *et al*. 2023b) rather than in the wild.

## Results

Allowing for plastic responses in *S. americanus* root-to-shoot ratios to sea level rise over the past century resulted in substantial changes in simulated trait values (Fig. 3a). The predicted root-to-shoot ratio decreased by 43% across the course of the simulation that only allowed for plastic responses to flooding, but under our point estimates, simulated Darwinian evolution partially offset this decline (Fig. 3a). Root-to-shoot ratios were predicted to be, on average, 22% lower in 2020 compared to 1920 under the ‘plasticity + evolution’ scenario and were 38% higher than those predicted under the plasticity-only scenario in 2020. Shifts in traits due to natural selection in response to sea level rise opposed those of plasticity because the optimal root-to-shoot ratio (*i.e.*, the trait value that maximized fitness) was, on average, higher than the mean root-to-shoot ratio, particularly under scenarios of increased flooding (Figs. 1, 2a). Thus, in our simulation — which was informed by *S. americanus* phenotypic data — selection favored plants with higher root-to-shoot ratios than those predicted by the plasticity-only simulation.

**Figure 3.**
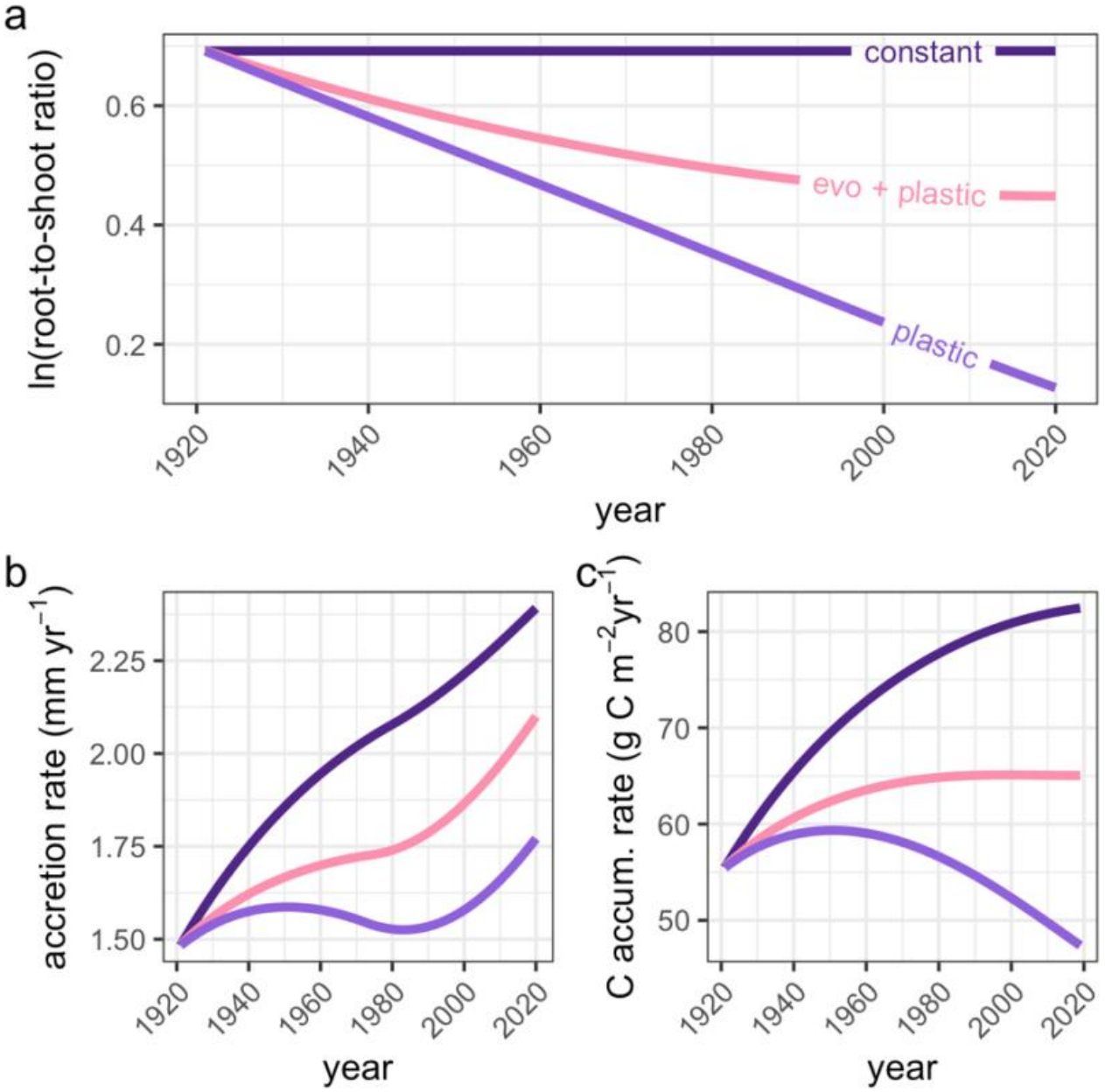
Simulated (**a**) natural-log of the root-to-shoot ratio, (**b**) accretion rate, and (**c**) carbon accumulation rate for three versions of the joint eco-evolutionary model: “constant” [dark purple] = wherein root-to-shoot ratio is kept constant across the course of the simulations (which aligns with current versions of the marsh ecosystem model), “plastic” [light purple] = wherein root-to-shoot ratio responds plastically to flooding (which increases through time given sea level rise), “evo + plastic” [pink] = wherein root-to-shoot ratio exhibits plastic responses and Darwinian evolution in response to flooding.

Accounting for plastic and evolutionary shifts in root-to-shoot ratio had large effects on marsh resiliency to sea level rise as evidenced by variation in simulated accretion and carbon accumulation rates (Fig. 3b,c). Simulated marshes that allowed for root-to-shoot ratio plasticity exhibited a 21% reduction in average accretion rates compared to simulations that assumed root-to-shoot ratios remained constant (average accretion rate_plastic_ = 1.58 mm/yr; average accretion rate_constant_ = 1.99 mm/yr). Simulated marshes that allowed for root-to-shoot plasticity and Darwinian evolution exhibited a 13% reduction in accretion rates compared to the constant scenario (accretion rate_evo + plastic_ = 1.74 mm/yr). These patterns mirror the simulated shifts in root-to-shoot ratios over time (Fig. 3a) because in our simulation accretion in the Chesapeake Bay over the past century was dominated by belowground contributions to accretion rather than the alternative mechanism in the model (*i.e.,* trapping of mineral sediment aboveground; Fig. S2). Differences in root-to-shoot ratios across scenarios also resulted in meaningful differences in predicted average carbon accumulation rates (Fig. 3c). Plasticity in root-to-shoot ratio reduced average carbon accumulation rates by 24%. Plasticity combined with Darwinian evolution reduced average carbon accumulation rates by 14% relative to a scenario where root-to-shoot ratio did not change across time.

The alternative formulations of the joint eco-evolutionary feedback model (*i.e.*, allowing plasticity, plasticity and evolution, or neither) yielded simulated predictions that we validated with phenotypic data. Comparing the simulations made from the eco-evolutionary feedback model parameterized and initiated with ancestral (*ca.* 1895-1947) phenotypic data to phenotypic data from descendant plants (*ca.* 2003-2016) (Vahsen *et al*. 2023b) suggested that plasticity is a dominant mechanism underlying root-to-shoot ratio change in response to sea level rise over the past century (Fig. 4; predicted r:s_plasticity_ = 1.14, r:s_evo+plastic_ = 1.57, r:s_constant_ = 2.00, mean observed r:s = 1.12).

**Figure 4.**
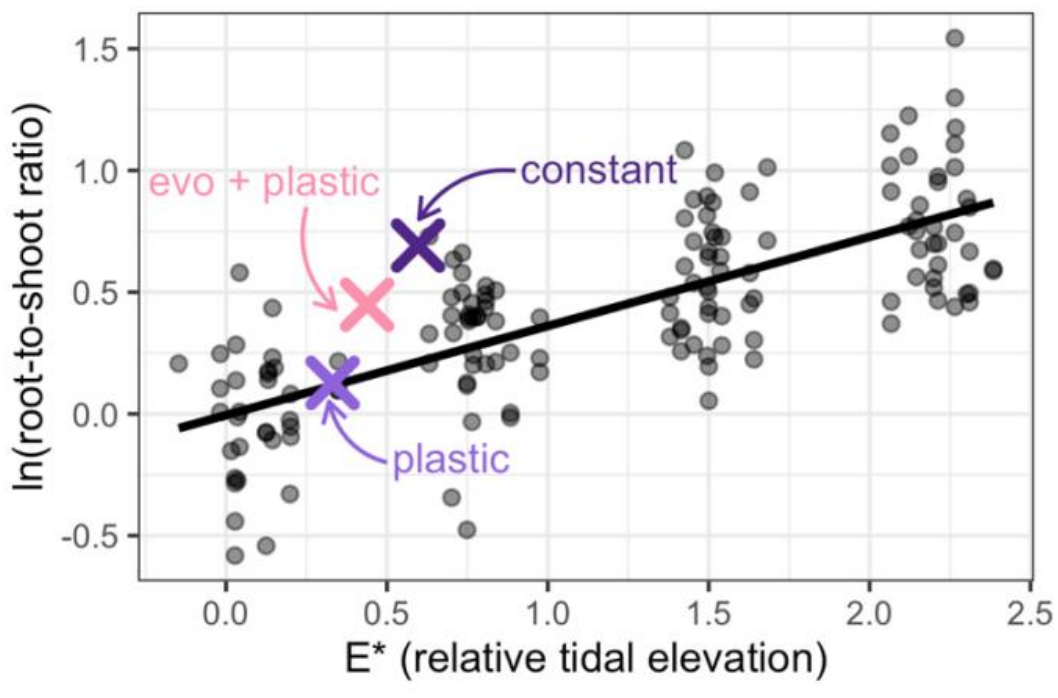
Comparison of predicted relative tidal elevation (higher values indicate less flooding) and natural-log of the root-to-shoot ratio in 2020 using the model parameterized with ancestral phenotypic data (colored Xs: constant = dark purple, plastic = light purple, evo + plastic = pink) to descendant data (points & black line; n = 150). The black line is a regression fit to the descendant phenotypic data (source: (Vahsen *et al*. 2023b).

## Discussion

Our simulations illustrate that plastic and nearly universally overlooked evolutionary processes can be accounted for in a tractable modeling framework. Notably, we found that failing to account for plasticity and evolution results in overpredictions of marsh resiliency. Our simulations showed that the reconstructive “plastic-only” projection of root-to-shoot ratio most aligned with descendant phenotypic data, suggesting that plasticity in response to sea level rise has been the dominant mechanism underlying shifts in root-to-shoot ratios over the past 100 years. This is consistent with findings from our previous work indicating that the evolution of root-to-shoot ratios explains about 10% of observed variation across ∼50 years (Vahsen *et al*. 2023a), and that mean trait evolution alone does not explain a significant proportion of variation when also accounting for plasticity (Vahsen *et al*. 2023b). This finding is also consistent with work on other systems (Franks *et al*. 2014) showing that plastic and evolutionary responses underlie trait responses on shorter (*i.e.*, decadal) timescales and that plasticity is often a stronger driver of phenotypic change (Anderson *et al*. 2012; Stamp & Hadfield 2020; Wang *et al*. 2010).

We anticipated simulated root-to-shoot ratios to decrease when allowing for plastic responses in the model — consistent with evidence from our mesocosm experiment (Vahsen *et al*. 2023b) and similar studies (Kirwan & Guntenspergen 2012; Langley *et al*. 2013; Mudd *et al*. 2009) — as coastal marsh plants invest more towards aboveground biomass production with greater inundation of the marsh surface as a resource optimization or stress avoidance strategy (Langley *et al*. 2013; Zhu *et al*. 2022). Allowing for plasticity in root-to-shoot ratio reduced the accretion rate of simulated marshes in a manner similar to the effect of elevated CO_2_ on mineral accretion rates reported in a recent study focusing on *S. americanus* (Lu *et al*. 2019b). We also found that the “plastic only” accretion rates were more dynamic and non-linear likely because inorganic sediment capture plays a greater role in determining total accretion rate when the marsh surface is at a lower relative tidal elevation (Fig. S2). Notably, our simulations illustrate that failing to account for functional responses of root-to-shoot ratio to flooding can have substantial consequences on predictions of marsh resilience to sea level rise (Fig. 3b,c). Our findings similarly illustrate that carbon accumulation capacity was substantially reduced in the plasticity-only simulation, which highlights the possibility that near-future forecasts of the global carbon budget may be inaccurate given the outsized role coastal marshes play in carbon storage worldwide (Holmquist *et al*. 2018).

Our finding that trait plasticity has been more important than trait evolution over the past century may reflect the nature of environmental change driven by sea level rise. Plasticity is a particularly beneficial strategy when environmental change is variable (Wang & Callaway 2022) as is the case with sea level rise, which, although is generally accelerating, exhibits considerable interannual variability (Dunn *et al*. 2026). Thus, plasticity may be a sufficient and necessary mechanism by which coastal marsh plants respond to accelerating sea level rise. However, the benefits of plasticity can be reduced under novel environment conditions (Diamond & Martin 2016). In contrast, rapid evolution, may enable populations to persist and perhaps even rebound under novel environments via evolutionary rescue (Bell 2013). It is unclear from our simulations whether we reached the limit of flooding at which rapid adaptive evolution would become highly beneficial, which could explain why plasticity appeared to have a stronger signal than did evolution. Continuing to characterize reaction norms of plants in response to increasingly novel environmental conditions will be important moving forward.

We recognize that other assumptions made to simplify our model excluded factors that may govern eco-evolutionary feedbacks. For example, we estimated broad sense heritability rather than narrow sense heritability, calculating repeatability of genotype replicates in the mesocosm experiment. Nonetheless, repeatability and broad sense heritability estimates are typically considered the upper estimates of heritability (but see Dohm 2002). Our estimate of heritability in this exercise was relatively low (h^2^ = 0.18), however, and reductions in heritability in our model simulations indicated that the emergent dynamics are relatively robust to lower values of trait heritability (Fig. S3). It is also likely that multiple environmental drivers are simultaneously acting as agents of selection on one or more trait(s). Thus, further knowledge could be gained by examining responses to several environmental factors (and interactions thereof) (Hendry 2016; MacColl 2011) and how trait variance/covariance alters the trajectory of eco-evolutionary feedbacks.

We highlight that interactions between plasticity and evolution in our joint eco-evolutionary model (and the resulting differences between the “plastic-only” and “plastic + evo” scenarios) were governed by the relative strength of plasticity, *b*, and the environmental sensitivity of selection, *B* — a parameter that is notoriously difficult to empirically parameterize (Chevin *et al*. 2010; Gauzere *et al*. 2020; Michel *et al*. 2014). In our empirically parameterized model, selection was less sensitive to environmental variation than was plasticity across the range of flooding experienced by the simulated marsh (Fig. 1 pink box, Fig. 2a). Selection consistently favored higher root-to-shoot ratios than those produced by plasticity alone, because given the initial starting elevation and flooding scenario, the gap between the optimal and mean phenotype widened through time. If the optimal phenotype fell below the mean phenotype, however, this would result in an additional decrease in root-to-shoot ratio under rising sea levels beyond the change induced by plasticity alone. This illustrates that determining environmental sensitivity of selection, which is rarely done, can support accurate characterization of the interactions between plasticity and evolution, and the trajectory of eco-evolutionary dynamics described by the emergent behavior of predictive models.

Finally, our simulations are explicitly deterministic and use point estimates of plant trait parameters. Predictions from the constant and “plastic-only” scenarios depend only on the reaction norm of the mean phenotype, which is well constrained by our data. Conversely, the “plastic + evolution” simulation depends on the position of the optimal phenotype relative to the mean phenotype across flooding levels, which is estimated with only a few points, and thus, substantial uncertainty (Fig. 2c,d). The magnitude of the evolutionary response, and the resulting eco-evolutionary dynamics here should be contextualized by our use of point estimates. Formally propagating uncertainty in parameters, processes, and initial conditions is an important next step to use eco-evolutionary models like the one described here in ecological forecasting efforts (Dietze 2017; Holmquist *et al*. 2026).

The findings presented here illustrate that integrating evolutionary and ecosystem models can be used to predict and explore the relative role(s) of plasticity and Darwinian evolution in shifting organismal traits and ecosystem processes over time. Our results indicate that accounting for trait plasticity can improve efforts to forecast the functioning and fate of coastal marsh ecosystems. Our modeling framework also highlights how evolution can potentially mediate important biophysical feedbacks that occur in marshes and other ecosystems. For example, our model showed how shifts in plant root-to-shoot ratios in one year can directly influence a selective agent acting on plant populations in the following year (*i.e.*, flooding).

Characterizing these and similar feedbacks between organisms and their environment may become more important as the strength of selection increases under expected environmental change and exposure of organisms to unprecedented extremes (IPCC 2023). Accordingly, using eco-evolutionary feedback models to reconstruct historical conditions and predict future scenarios can aid in addressing management concerns tied to organismal responses to changing environmental conditions. For example, marsh accretion models like MEM and CMEM are used to assess marsh vulnerability to sea level rise and coinciding losses of ecosystem services (Holmquist *et al*. 2026; Mack *et al*. 2023; Schile *et al*. 2014). Our results suggest that assuming plant traits are fixed may overestimate marsh resilience and carbon accumulation by considerable magnitudes, on average (>10%), which could affect management decisions on when and how to intervene with restoration efforts. Differential ecosystem responses considering rapid evolution suggest that genetically variable plants may be useful in restoration and conservation efforts, as those populations serve as the material upon which selection can act.

## Acknowledgments

We thank A.M. Willson for providing feedback during model development, as well as B.L. Bertolet, M. Dasari, S.B. Endriss, and C.R. Olson for reviewing drafts of the manuscript. We acknowledge the following funding sources that supported this work: National Science Foundation DEB 1655781, DEB 1655702 (MJB, JPM, JSM); U.S. Department of Energy National Institute for Climatic Change Research Coastal Center (JPM); National Science Foundation Long-Term Research in Environmental Biology Program (DEB 0950080, DEB 1457100, DEB 1557009, DEB-2051343)(JPM); the Smithsonian Environmental Research Center (JPM); United States Coastal Research Program W912HZ-2020003 (MLV); U.S. Geological Survey Southeast Climate Adaptation Science Center and Northeast Climate Adaptation Science Center (JA). Any use of trade, firm, or product names is for descriptive purposes only and does not imply endorsement by the U.S. Government.

## Author Contributions

Conceptualization: MLV, MJB, JPM, JSM Methodology: MLV, JA, JSM

Analysis: MLV, JA, SDB

Funding acquisition: MLV, JA, MJB, JPM, JSM Writing – original draft: MLV

Writing – review & editing: MLV, JA, MJB, JPM, JSM, SDB

**Competing Interest Statement:**

The authors declare there are no competing interests.

**Data and code availability statement:**

All data and code for the analyses are available via an archived Zenodo repository (doi: 10.5281/zenodo.25529499).

## Notes

### Competing Interest Statement

The authors have declared no competing interest.

