## Supplement for "Plastic and evolutionary responses of plants to sea level rise alter marsh ecosystem processes: Lessons from an eco-evolutionary model"

*This information product has been peer reviewed and approved for publication by the U.S. Geological Survey.*

**Email:** megan.vahsen@uga.edu


**This PDF file includes:**

Figures S1 to S3

Table S1

Supplementary References

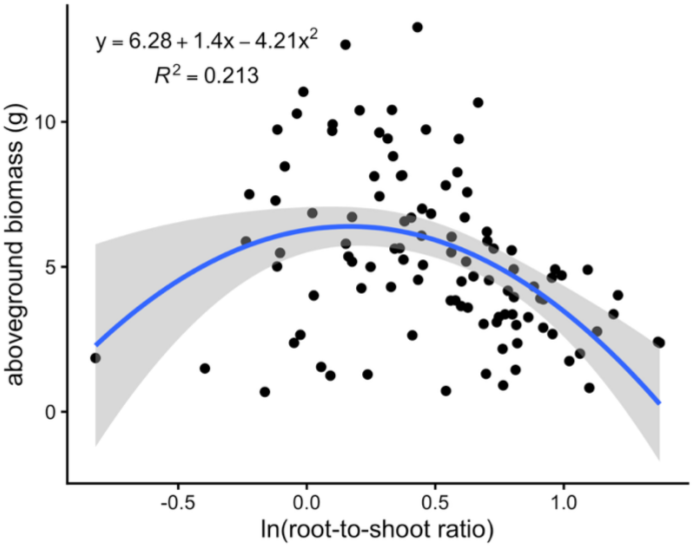


**Figure S1**. Relationship between the natural-log of the root-to-shoot ratio and aboveground biomass for *Schoenoplectus americanus* plants in a mesocosm experiment (Vahsen *et al.*, 2023b). Points represent replicates of different genotypes of *S. americanus* and the blue line with a band represents a quadratic regression with 95% confidence interval. The absolute value of the quadratic regression coefficient value printed in the top left of the graph informs the strength of stabilizing selection ($\gamma$) as described in the eco-evolutionary model.

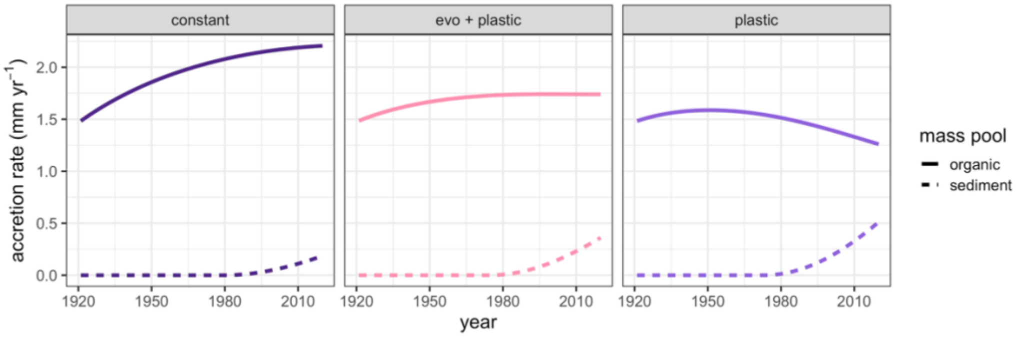


**Fig. S2.** Predicted organic and inorganic (sediment) accretion rates for the three modeling scenarios across the simulation period (1920-2020). The sum of the organic and sediment accretion rates is the total accretion rate, or the total change in elevation on an annual timestep.

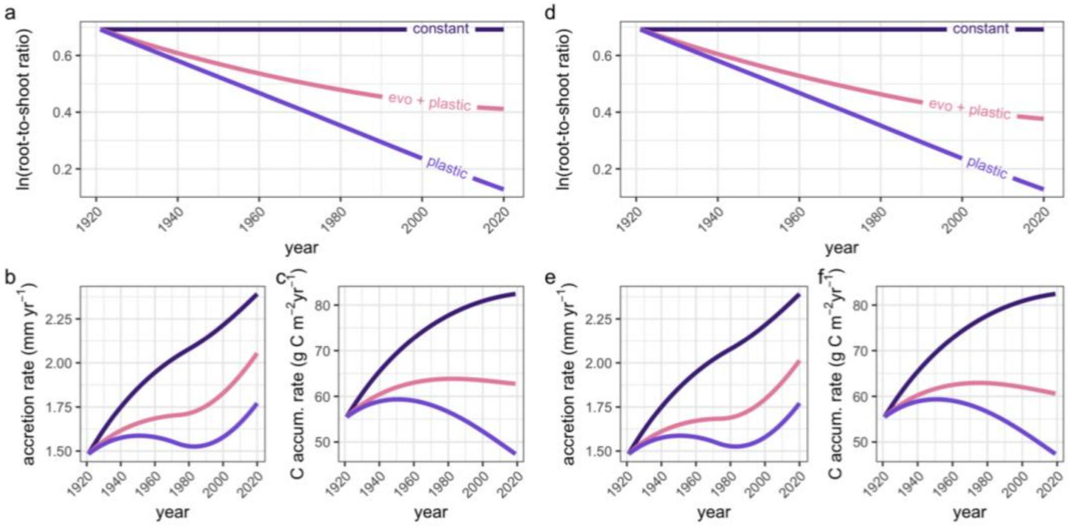


**Fig. S3.** Results of simulation when estimates of heritability ($h^2$) are reduced to $h^2 = 0.16$ (**a-c**) and $h^2 = 0.14$ (**d-f**). Simulated (**a, d**) natural-log of the root-to-shoot ratio, (**b, e**) accretion rate, and (**c, f**) carbon accumulation rate for three versions of the joint eco-evolutionary model: “constant” [dark purple] = wherein root-to-shoot ratio is kept constant across the course of the simulations (which aligns with current versions of the marsh ecosystem model), “plastic” [light purple] = wherein root-to-shoot ratio responds plastically to flooding (which increases through time given sea level rise), “evo + plastic” [pink] = wherein root-to-shoot ratio exhibits plastic responses and Darwinian evolution in response to flooding.

**Table S1.** Parameter values for the joint eco-evolutionary model. All parameters that are “empirically constrained” are derived from data from the experiment described briefly in the *Model Parameterization* section and described in more detail in (1).

| Parameter | Description | Value | Units | Source |
|---|---|---|---|---|
| $T$ | Length of simulation | 100 | years | Roughly the time horizon between ancestral and descendant cohorts |
| $R$ | Total sea-level rise in simulation | 37.5 | cm | Assumes linear historical sea-level rise |
| $r_0$ | Initial rate of sea-level rise | 0.375 | $\text{cm yr}^{-1}$ | NOAA historical data (2, 3) |
| $n_t$ | Number of tides per year | 704 | - | Typical for Chesapeake Bay (5) |
| $m$ | Suspended sediment concentration | $3e^{-5}$ | $\text{g cm}^{-3}$ | Reasonable value from previous Marsh Equilibrium Model simulations |
| $q$ | Capture coefficient | 2.8 | - | Reasonable value from previous Marsh Equilibrium Model simulations |
| $E(0)$ | Initial surface elevation | 7 | cm (NAVD88) | Calculated using accretion and core data |
| $E_h(0)$ | Initial mean high water | -4.3 | cm (NAVD88) | 2019 Annapolis tidal gauge data and historical sea-level rise data (6) |
| $E_l(0)$ | Initial mean low water | -34.8 | cm (NAVD88) | 2019 Annapolis tidal gauge data and historical sea-level rise data (6) |
| $E_\mu(0)$ | Initial mean sea level | -19.6 | cm (NAVD88) | 2019 Annapolis tidal gauge data and historical sea-level rise data (6) |
| $E_{max}$ | Maximum vegetation elevation | 59.3 | cm (NAVD88) | Empirically constrained |
| $E_{min}$ | Minimum vegetation elevation | -10.6 | cm (NAVD88) | Empirically constrained |
| $B_{max}$ | Peak aboveground biomass | 0.09 | $\text{g cm}^{-2}$ | Empirically constrained |
| $k_r$ | Recalcitrant fraction | 0.2 | - | Reasonable value from previous MEM simulations |
| $\phi$ | Belowground turnover rate | 0.55 | $\text{yr}^{-1}$ | (4) |
| $\rho_m$ | Mineral packing density | 1.99 | $\text{g cm}^{-3}$ | (5) |
| $\rho_o$ | Organic packing density | 0.085 | $\text{g cm}^{-3}$ | (5) |
| $a$ | Intercept of mean phenotype reaction norm | -0.01 | - | Empirically constrained from (1) |
| $b$ | Slope of mean phenotype reaction norm (plasticity) | 0.40 | - | Empirically constrained from (1) |
| $A$ | Intercept of optimal phenotype reaction norm | 0.12 | - | Empirically constrained from (1) |
| $B$ | Slope of optimal phenotype reaction norm (environmental sensitivity of selection) | 0.34 | - | Empirically constrained from (1) |
| $\sigma_p^2$ | Phenotypic variation | 0.05 | - | Empirically constrained from (1) |
| $\gamma$ | Strength of selection | -4.2 | - | Empirically constrained from (1) |
| $h^2$ | Narrow-sense heritability | 0.18 | - | Empirically constrained from (1) |
